# SCO2835 is required for cellulose-like glycan secretion in *Streptomyces coelicolor*

**DOI:** 10.64898/2026.12.10.773147

**Authors:** Chennan Yang, Joost Willemse, Xiaobo Zhong, Dennis Claessen

**Author notes:** Correspondence (X. Zhong); (D. Claessen).

## Abstract

**Background:** Surface polysaccharide secretion requires coordinated remodeling of the bacterial cell envelope, yet how this process is spatially organized in Gram-positive bacteria remains poorly understood. In *Streptomyces coelicolor*, a cellulose-like glycan is synthesized at growing hyphal tips and must traverse the thick peptidoglycan layer before being deposited at the cell surface. Here, we investigated the function of SCO2835, a previously uncharacterized protein encoded within the cellulose-like glycan biosynthetic gene cluster.

**Results:** Loss of SCO2835 impaired growth under hyperosmotic conditions, reduced cellulose-like glycan deposition, and increased susceptibility to lysozyme, accompanied by the formation of cell wall-deficient cells at hyphal tips. SCO2835 contains a functional N-terminal signal peptide and localizes predominantly to actively growing hyphal tips. Bacterial two-hybrid analyses revealed interactions between SCO2835 and components of the glycan secretion machinery, including CslZ, CslA, GlxA and StlP. Biochemical analyses further demonstrated that SCO2835 binds β-(1,4)-linked glycans, including peptidoglycan.

**Conclusions:** These findings identify SCO2835 as a component of the cellulose-like glycan secretion machinery in *S. coelicolor*. We propose that SCO2835 contributes to glycan secretion at hyphal tips by linking the secretion machinery to the cell envelope, thereby supporting cell-envelope integrity and bacterial morphogenesis.

## INTRODUCTION

The bacterial cell wall is an essential macromolecular assembly that maintains cell shape, withstands turgor pressure, and protects the cell from environmental challenges [1] [2] [3]. A conserved component is peptidoglycan (PG), which is a mesh-like polymer composed of linear glycan strands of alternating N-acetylglucosamine (GlcNAc) and N-acetylmuramic acid (MurNAc) residues linked by β-(1,4) glycosidic bonds. Adjacent glycan strand are covalently cross-linked via short peptide stems [4] [5] [6]. Besides PG, the cell wall often contains additional components, including surface (S)-layers, glycopolymers such as wall teichoic acids (WTA), and extracellular polysaccharides, that contribute to its architecture and function [7] [8]. The maintenance of cell wall homeostasis depends on the coordinated and spatially regulated activity of cell wall synthesis and remodeling enzymes [9], which together govern cell wall assembly and turnover during growth and division.

Streptomycetes are filamentous, soil-dwelling Gram-positive bacteria renowned as the predominant natural producers of antibiotics and other bioactive specialized metabolites [10] [11] [12]. These bacteria grow by apical tip extension, during which new cell wall material is inserted at the hyphal apex [8] [13]. The extending tips feature a multilayered architecture comprising PG, WTA and extracellular glycans, including a cellulose-like glycan and poly-N-acetylglucosamine, which collectively contribute to cell wall integrity and morphogenesis [14]. However, the mechanism by which these extracellular glycans traverse the thick PG layer and are deposited at the cell surface remains poorly understood [15]. In *S. coelicolor*, biosynthesis of the cellulose-like glycan is carried out by a localized biosynthetic complex, in which the GT-2 family cellulose synthase CslA functions together with the radical copper oxidase GlxA to polymerize UDP-sugars into glycan chain at the membrane-PG interface [16]. Following polymerization, transit of the nascent glycan chain through the PG layer requires the cooperated action of the glucanase CslZ and the lytic polysaccharide monooxygenase protein LpmP, which are proposed to locally cleave the cell wall matrix thereby creating a passage for the polymer [17]. Indeed, deletion of both *lpmP* and *cslZ* abolished the deposition of cellulose-like glycan at hyphal tips [17]. These findings establish that localized and enzymatically controlled remodeling of the PG is required for apical cellulose-like glycan deposition at the cell surface.

We recently showed that the stomatin-like protein StlP is required for the formation of a membrane microdomain that spatially confines the biosynthetic machinery for both PG and the surface cellulose-like glycan at hyphal tips [18]. The absence of StlP led to aberrant branching, thinning of the cell wall and the extrusion of cell-wall deficient cells. Interestingly, we found that StlP strongly interacts with components of the cellulose-like glycan biosynthetic machinery and with the uncharacterized protein SCO2835 [18], encoded within the same gene cluster.

Here, we characterize SCO2835 as a component of the glycan biosynthetic machinery that not only interacts with StlP, but also with CslA, GlxA and CslZ. Loss of SCO2835 significantly reduces cellulose-like glycan deposition at hyphal tips and leads to increased lysozyme sensitivity, impaired colony development, and extrusion of cell wall-deficient cells from growing hyphae. SCO2835 binds to PG sacculi, with enhanced binding following WTA depletion, suggesting that WTA modulates its interaction with PG. Together, our findings identify SCO2835 as a component of the surface glycan biosynthetic machinery and support a model in which localized PG remodeling creates a permissive environment for glycan extrusion.

## METHODS

### Bacterial strains and culture conditions

All strains used in this study are listed in Supplementary Table 1. Mannitol soy flour (MS) agar medium [14] was used for spore collection. For conjugation experiments, the MS agar medium was supplemented with 10 mM MgCl₂. Phenotypic analyses were performed on solid MS, R5 [19] and LPMA media [20]. For analyses involving cell wall-deficient (CWD) cells, liquid L-Phase broth (LPB) medium was used [20]. Tryptone soy broth with 10.3% sucrose (TSBS) [19] was used for studying glycan deposition and protein localization.

*Escherichia coli* strains DH5α and BL21(DE3) were used for routine cloning and protein expression, respectively. *E. coli* ET12567 harboring pUZ8002 was used for preparation of unmethylated plasmid DNA and for conjugation into *Streptomyces* [21]. For bacterial two-hybrid analyses, *E. coli* strain BTH101 (Euromedex) was used [17]. *E. coli* strains for bacterial two-hybrid analyses were grown on M63 medium at 30 °C [22]. Other *E. coli* strains were grown at 37 °C in Lysogeny broth (LB) medium supplemented with the appropriate antibiotics, if necessary.

### Bioinformatic analyses

Conserved domain of SCO2835 was predicted by NCBI (https://www.ncbi.nlm.nih.gov/).

### Construction of plasmids and strains

For heterologous expression of SCO2835 in *E. coli*, the DNA fragment corresponding to nucleotides 211-1059 of the *sco2835* coding sequence, excluding the N-terminal signal peptide (nucleotides 1-90) and transmembrane region (nucleotides 91-210) was codon-optimized using the IDT Codon Optimization Tool and synthesized by Novagen (see Additional file 1 for the codon-optimized sequence). The synthesized fragment was subsequently used as a template for PCR amplification with primers co35-F and co35-R (see Supplementary Table 2 for all primers used in this study) to generate the insert for cloning into pET21b (Novagen), yielding pET21b-sco2835 (see Supplementary Table 3 for all plasmids used in this study), which was subsequently introduced into *E. coli* BL21(DE3) by heat-shock transformation [23].

The marker-less *sco2835* mutant (Δ*sco2835*) was generated in wild-type *S. coelicolor* M145 using the two-step homologous recombination strategy with the thermally unstable plasmid pWHM3 and the Cre-loxP system as described [24]. Briefly, the 1,497 bp regions upstream and 1,500 bp downstream of *sco2835* and the apramycin resistance cassette (aac3(IV)) fragment were amplified using primer pairs upstream2835-F/upstream2835-R, downstream2835-F/downstream2835-R, and apra2835-F/apra2835-R, respectively, and assembled with BamHI-linearized pWHM3. The assembled *sco2835* knockout plasmid (pWHM3-KO2835) was then introduced into *S. coelicolor* by conjugation [19] to replace nucleotides −3 to +1059 relative to the *sco2835* start codon with a loxP-flanked *aac3(IV)*. The resistance marker was subsequently excised by introducing a Cre recombinase encoded on plasmid pUWL-Cre, which was introduced via conjugation [25]. The resulting mutant was verified by PCR and DNA sequencing.

For complementation studies, the constitutive *gapAp* promoter from *sco1947* and the coding sequence of *sco2835* were amplified from genomic DNA of *S. coelicolor* M145 using primer pairs gapA-F/gapA-R and 2835-F/2835-F/2835-R, respectively. The amplified fragments were assembled into pIJ82 [18], which had been linearized with EcoRV, generating the hygromycin-resistant plasmid pIJ82-*gapAp2835*. The resulting construct was introduced into the Δ*sco2835* strain by conjugation, yielding the hygromycin-resistant complemented strain Δ*sco2835*+*2835*, which constitutively expresses *sco2835*.

For subcellular localization of SCO2835, the superfolder fluorescent protein (sfGFP) coding sequence was amplified using primers sfGFP-F/sfGFP-R from the laboratory collection [26]. The amplified fragment was assembled into pIJ82-*gapAp2835*, previously linearized by BamHI, using Gibson assembly to generate pIJ82-*sco2835sfGFP*, encoding SCO2835 with a C-terminal sfGFP fusion. The resulting plasmid was introduced into the Δ*sco2835* strain by conjugation, yielding the hygromycin-resistant strain Δ*sco2835*+*sco2835-sfGFP*, which constitutively expresses the SCO2835-sfGFP fusion.

For bacterial two-hybrid analyses, gene fragments encoding SCO2835 lacking signal sequences were amplified using primer pair 2835-BTH-F/2835-BTH-R. The PCR products were cloned into pKNT25 or pUT18 vectors [27], linearized with HindIII, generating 2835Δ_SP_-T25 and 2835Δ_SP_-T18, respectively. The remaining plasmids (pXZ6, pXZ19, pXZ20, pXZ21, pXZ22, pXZ23, pXZ24, pXZ25, pXZ26, pXZ27, pXZ28 and pXZ9), were obtained from the laboratory collection [18]. These plasmids express the full-length versions of LpmP, StlP, SCO2835, CslA, GlxA and CslZ, respectively, fused to the C-terminal of either the T25 or T18 fragment of adenylate cyclase.

All plasmids in this work were constructed by the Gibson assembly.

### Microscopy

To visualize CWD cells, fresh spores of *S. coelicolor* M145, Δ*sco2835* and the complemented strain were inoculated into 10 mL of LPB medium in 50 mL unbaffled Erlenmeyer flasks and incubated at 30 °C while shaking at 100 rpm min^-1^ for 16 h. For visualization of membrane and nucleic acids, FM4-64 (0.05 mg mL^-1^) and SYTO-9 (0.5 μM; Sigma) were used, respectively. Images were acquired using a ZEISS Axio Imager M2 microscope, with Z-stack acquisitions where required.

Visualization and quantification of the cellulose-like glycan at hyphal tips was performed using calcofluor white (CFW) staining as previous described [17], with modified as follows. Briefly, freshly prepared spores from *S. coelicolor* M145, Δ*sco2835* and the complemented strain were inoculated into 100 mL of TSBS in 250 mL unbaffled Erlenmeyer flasks containing metal coils, at a final concentration of 10⁶ CFU mL⁻¹. Cultures were incubated at 30 °C while shaking at 200 rpm min^-1^ for 16 h. Fluorescent images were acquired using a ZEISS Axio Imager M2 equipped with a DAPI filter set (excitation, 335-383 nm; emission, 420-470 nm; beam splitter, 395 nm). CFW was excited using an X-Cite Xylis LED light source at 10% intensity. Images were captured with a ZEISS Axiocam 705 camera with a 100x oil-immersion objective (NA 1.30), an exposure time of 100 ms, and 1x1 binning. All acquisition parameters were kept constant across samples. For fluorescence quantification, square regions of interest (5.5 μm x 5.5 μm) were defined at hyphal tips. Twenty tips per strain were randomly selected and fluorescence intensity was quantified using ImageJ (1.53m/Java 1.8.0-internal/32-bit) powered by ImJoy (Version 0.11.39).

For localization of SCO2835, fresh spores of M145 and Δ*sco2835*+*sco2835-sfGFP* were cultured under same conditions as those used for the CFW staining assay. Fluorescent images were taken by a ZEISS Axio Imager M2 microscope equipped with a GFP filter set (excitation, 470-490 nm; emission, 500-530 nm; beam splitter, 495 nm). If necessary, Z-stack acquisitions were used.

### Lysozyme sensitivity assays

Lysozyme sensitivity was essentially assessed as previously described [17] for *S. coelicolor* M145, Δ*sco2835*, Δ*cslA* [17] and the complemented strain (Δ*sco2835*+sco*2835*).

### Bacterial two-hybrid assay

Bacterial two-hybrid analyses were essentially performed as described [17] with different pairs of plasmids. The corresponding plasmid pairs were co-transformed into competent *E. coli* BTH101 cells to generate strains BTH1–BTH16, with the following combinations: pXZ22/pXZ19 (T25-2835/T18-LpmP), pXZ22/pXZ25 (T25-2835/T18-CslA), pXZ22/pXZ27 (T25-2835/T18-GlxA), pXZ22/pXZ9 (T25-2835/T18-CslZ), 2835_ΔSP_-T25/pXZ19 (2835_ΔSP_-T25/T18-LpmP), 2835_ΔSP_-T25/pXZ25 (2835_ΔSP_-T25/T18-CslA), 2835ΔSP-T25/pXZ27 (2835_ΔSP_-T25/T18-GlxA), 2835_ΔSP_-T25/pXZ9 (2835_ΔSP_-T25/T18-CslZ), pXZ23/pXZ6 (T18-2835/T25-LpmP), pXZ23/pXZ24 (T18-2835/T25-CslA), pXZ23/pXZ26 (T18-2835/T25-GlxA), pXZ23/pXZ28 (T18-2835/T25-CslZ), 2835ΔSP-T18/pXZ6 (2835_ΔSP_-T18/T25-LpmP), 2835_ΔSP_-T18/pXZ24 (2835_ΔSP_-T18/T25-CslA), 2835_ΔSP_-T18/pXZ26 (2835_ΔSP_-T18/T25-GlxA) and 2835_ΔSP_-T18/pXZ28 (2835_ΔSP_-T18/T25-CslZ). Control strains BTH17 and BTH18, carrying pUT18C/pKT25 (T18/T25) and pUT18C-Zip/pKT25-Zip (T18-Zip/T25-Zip), respectively, were also included, together with the positive-control combinations pXZ21/pXZ22 (T25-2835/T18-StlP) and pXZ20/pXZ23 (T18-2835/T25-StlP).

### β-lactamase secretion assay

To assess whether SCO2835 is secreted, we used a *β*-lactamase (BlaM) reporter assay, as previously described [28]. Three pIJ82-derived plasmids were constructed: the empty vector pIJ82 as a negative control, pIJ82-*gapAp-blaM_ΔSP_* as the test construct encoding a BlaM fusion in which the native signal peptide of BlaM was replaced by N-terminal 90 bp of *sco2835*, and pIJ82-*gapAp*-*blaM_FL_* as a positive control expressing BlaM with its original signal peptide. For the test construct, the *gapAp* promotor and the DNA fragment encoding the N-terminal 90 bp of *sco2835* were amplified from gDNA of *S. coelicolor* M145 strain using primer pairs gapAp35sp-F/gapAp35sp-R and sp35-F/sp35-R, respectively. The *blaM* coding fragment lacking its native signal peptide was amplified with primers ampr-F/ampr-R by PCR using pET21b as the template. The three fragments were assembled into XbaI-linearized pIJ82 by Gibson assembly. As a positive control, the *gapAp* promoter and full-length *blaM* coding sequence were amplified using primer pairs gapAamp-F/gapAamp-R and ssAmp-F/ssAmp-R, respectively, and assembled into XbaI-linearized pIJ82 using same procedure. The resulting plasmids were introduced into *E. coli* DH5α and transformants were selected on LB agar supplemented with hygromycin (100 μg mL^-1^).

To evaluate *β*-lactamase-mediated antibiotic resistance, all strains were grown for 16 hours at 37 °C, after which 5 μL of these cultures were spotted onto LB agar plates with either hygromycin (100 μg mL^-1^) or ampicillin (100 μg mL^-1^). Growth on ampicillin-containing medium was used as an indicator of successful secretion of *β*-lactamase.

### Expression and purification of SCO2835

Recombinant SCO2835 was expressed in *E. coli* BL21 cells and purified using nickel affinity chromatography. To purify SCO2835, *E. coli* cells harboring plasmid pET21b-sco2835 (Supplementary Table 2) were cultured at 37 °C to an OD_600_ of 0.8 in LB medium supplemented with 100 μg mL^-1^ ampicillin. Then, expression was induced by adding 0.5 mM isopropyl β-D-1-thiogalactopyranoside and cells were grown at 16 °C for 18 h. Cell pellets were harvested by centrifugation and resuspended in lysis buffer (50 mM HEPES, pH 8.0, 200 mM NaCl). Cells were disrupted using a high-pressure homogenizer (NanoGenizer) at 15,000 psi, 75% speed, target volume of 10 mL for 10 cycles. The lysate was clarified by centrifugation at 20000 × *g* for 40 min at 4 °C, and the supernatant was collected for purification.

The clarified lysate was loaded onto a Ni²⁺-NTA affinity column containing 5 mL resin (GE Healthcare) pre-equilibrated with 20 mL lysis buffer. After binding, the column was washed with 50 mL lysis buffer containing gradient concentrations of imidazole (10 mM, 50 mM, 100 mM and 200 mM) to remove non-specifically bound proteins. The target protein was eluted using 5 mL lysis buffer supplemented with 500 mM imidazole.

Eluted fractions containing SCO2835 protein were pooled and subjected to buffer exchange and concentration using a 10 kDa molecular weight cutoff regenerated cellulose centrifugal filter (Millipore) until imidazole concentration less than 1 mM. For binding assays, imidazole was removed by exchanging HEPES buffer2 (50 mM HEPES, pH 6.5, 200 mM NaCl). Protein samples were concentrated to the desired concentration for downstream analyses, and purity was assessed by SDS-PAGE and Western Blotting used the monoclonal ANTI-6xHis antibody (Sigma) and an anti-mouse lgG-alkaline phosphatase (Sigma) as the primary and secondary antibody, respectively.

### Isolation of PG sacculi

PG sacculi were isolated from *Streptomyces lividans* 66 and *S. coelicolor* M145 as described previously [29]. Briefly, cell biomass was harvested and boiled in 0.25 % (w/v) SDS in 0.1 M Tris-HCl (pH 7.0) to lyse cells and remove membrane components and proteins. The insoluble sacculi were collected and extensively washed with Milli-Q water to remove residual SDS. The washed material was subjected to sonication and treated with DNase, RNase, and trypsin to remove nucleic acids and remaining proteins. Enzymes were subsequently inactivated by boiling with 0.25 % (w/v) SDS in 0.1 M Tris-HCl (pH 7.0), followed by four additional washing steps with Milli-Q water.

For acquisition of WTA-depleted PG sacculi, the isolated sacculi were treated with 1 M HCl at 37 °C with shaking at 300 rpm min^-1^ for 1h [29], followed by washing with Milli-Q water.

### Substrate binding assay

To assess the interaction of SCO2835 with different carbohydrate polymers, binding assays were performed as previously described [17]. Briefly, 10 μg purified protein was incubated at room temperature for 2 h with 10 μL PG from *S. coelicolor* or *S. lividans* (with or without WTAs), or 2% suspension of *Bacillus subtilis* (Sigma) PG in Milli-Q water, or 5 mg α-chitin from crab shells (Sigma), or 5 mg microcrystalline cellulose (Sigma). All reactions were performed in 20 μL HEPES buffer 2 (50 mM HEPES, pH 6.5, 200 mM NaCl). After incubation, samples were centrifuged at 14,000 × *g* for 10 min. The supernatant was collected as the unbound fraction. The pellet was washed three times with HEPES buffer 2, resuspended, boiled for 10 min with loading buffer containing DTT, and centrifuged again to obtain the bound protein fraction. Samples were then analyzed with SDS-PAGE using a 12.5% SDS-PAGE gel or by Western Blotting.

## RESULTS

### SCO2835 is required for *Streptomyces* growth under hyperosmotic stress

SCO2835 is encoded within the cellulose-like glycan biosynthetic gene cluster, whose other members have previously been implicated in growth, morphogenesis and cell wall integrity, particularly under conditions of hyperosmotic stress [15]. To elucidate its physiological function, we constructed a deletion mutant by replacing *sco2835* with an apramycin resistance cassette flanked by *loxP* sites, followed by removal of the cassette using the Cre–loxp system (21). Given the developmental phenotypes previously associated with genes in this cluster, we examined whether deletion of *sco2835* similarly affects colony growth. Colony sizes were compared among the parental strain M145, the Δ*sco2835* mutant, the complemented strain (Δ*sco2835* + *gapAp-sco2835*), and the *stlP* mutant (Δ*stlP*) on MS, R5, and LPMA media. On MS medium, colony sizes were comparable between M145 (1.83 ± 0.08 mm), Δ*sco2835* (1.72 ± 0.32 mm), the complemented mutant and the *stlP* mutant (Fig. 1A). In contrast, on R5 medium containing 10% sucrose, deletion of *sco2835* resulted in a clear reduction in colony size, from 1.39 ± 0.14 mm in M145 to 0.89 ± 0.17 mm in Δ*sco2835*, comparable to the reduction in colony size of the *stlP* mutant (Fig 1A). This phenotype became even more pronounced on LPMA medium, which contains 20% sucrose. Under these conditions, Δ*sco2835* formed markedly smaller colonies (0.55 ± 0.08 mm) than the parental strain M145 (1.19 ± 0.26 mm), as did the Δ*stlP* strain ([18]; Fig. 1B). Expression of SCO2835 from the constitutive *gapAp* promoter partially restored colony size to 0.89 ± 0.11 mm. To further study the phenotype, we examined whether loss of SCO2835 affects hyphal tip morphology under hyperosmotic conditions in liquid culture. Cultures grown in LPB (containing 20% sucrose) were stained with FM4-64 to visualize membranes and SYTO9 to visualize nucleic acids, then examined by fluorescence microscopy. In the Δ*sco2835*, we observed cell wall-deficient (CWD) cells were extruding from hyphal tips (Fig. 1C), which were substantially larger than spores and showed both membrane and nucleic acid signals. In contrast, the complemented strain exhibited only excess membrane structures, with no detectable dual-positive CWD-like cells, indicating that reintroduction of SCO2835 suppressed this phenotype (Fig. 1C).

**Figure 1.**
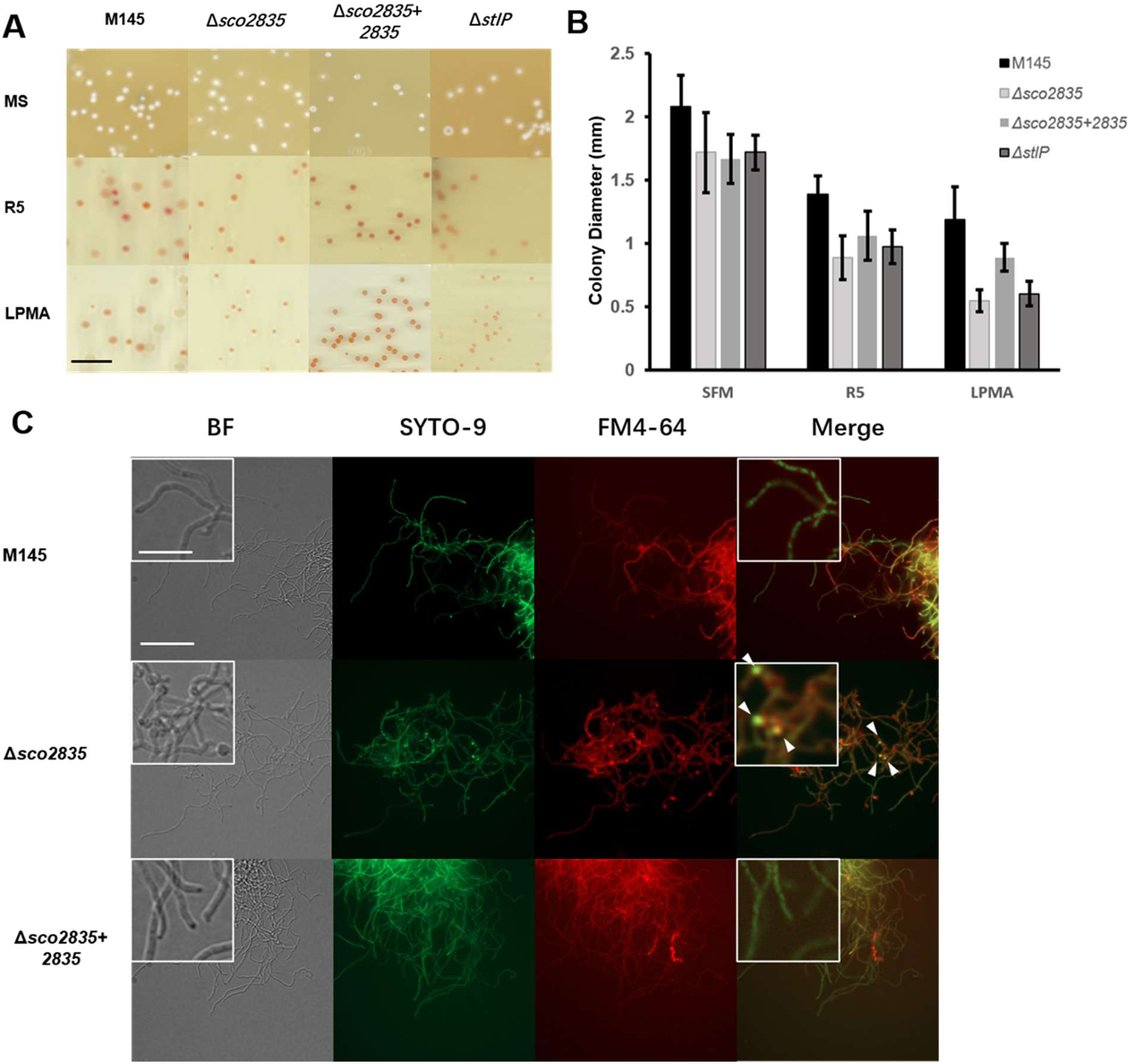
Deletion of *sco2835* alters the morphogenesis under osmotic stress. (A) Colony morphology of the parental strain M145, Δ*sco2835*, the complemented strain, and Δ*stlP* grown on MS, R5, and LPMA agar plates for 3 days. The Δ*sco2835* formed noticeably smaller colonies than the parental strain M145. Scale bar presents 1 cm. (B) Quantitative analysis of colony diameter. On LPMA medium, Δ*sco2835* and Δ*stlP* exhibited colonies approximately twice smaller than those of M145, while complementation partially restored the phenotype. (C) Mycelial morphology of strains grown in LPB medium. Mycelium was labeled with SYTO-9 (nucleic acids) and FM4-64 (lipids). CWD cells are indicated with white arrows. Scale bar presents 20 μm in main picture and 1 μm in inlays.

Together, these findings indicate that SCO2835 contributes to normal morphogenesis and limits the formation of CWD-like cells under hyperosmotic conditions, with its contribution becoming more pronounced as osmotic stress increases.

### Deletion of *sco2835* affects deposition of the cellulose-like glycan at hyphal tips

We previously showed that the cellulose-like glycan is synthesized at hyphal tips and protects against lysozyme [30]. To assess the role of SCO2835 in glycan deposition, we stained hyphae with calcofluor white, which labels this β-(1,4)-linked glycan, and visualized its location. In the parental strain, strong fluorescence was observed at growing hyphal tips, consistent with localized glycan deposition. In contrast, tip-associated fluorescence was markedly reduced in the *sco2835* mutant (Δ*sco2835*) (Fig. 2A). Quantitative analysis confirmed a strong reduction in tip-associated fluorescence in the Δ*sco2835* strain, with fluorescence intensity reaching only ∼25% of that observed in the parental strain (Fig. 2B). Reintroduction of *sco2835* under control of the constitutive *gapAp* promoter largely restored fluorescence, reaching approximately 78% of the wild-type level (Fig. 2B). These findings indicate that SCO2835 is required for proper deposition of the cellulose-like glycan at hyphal tips.

**Figure 2.**
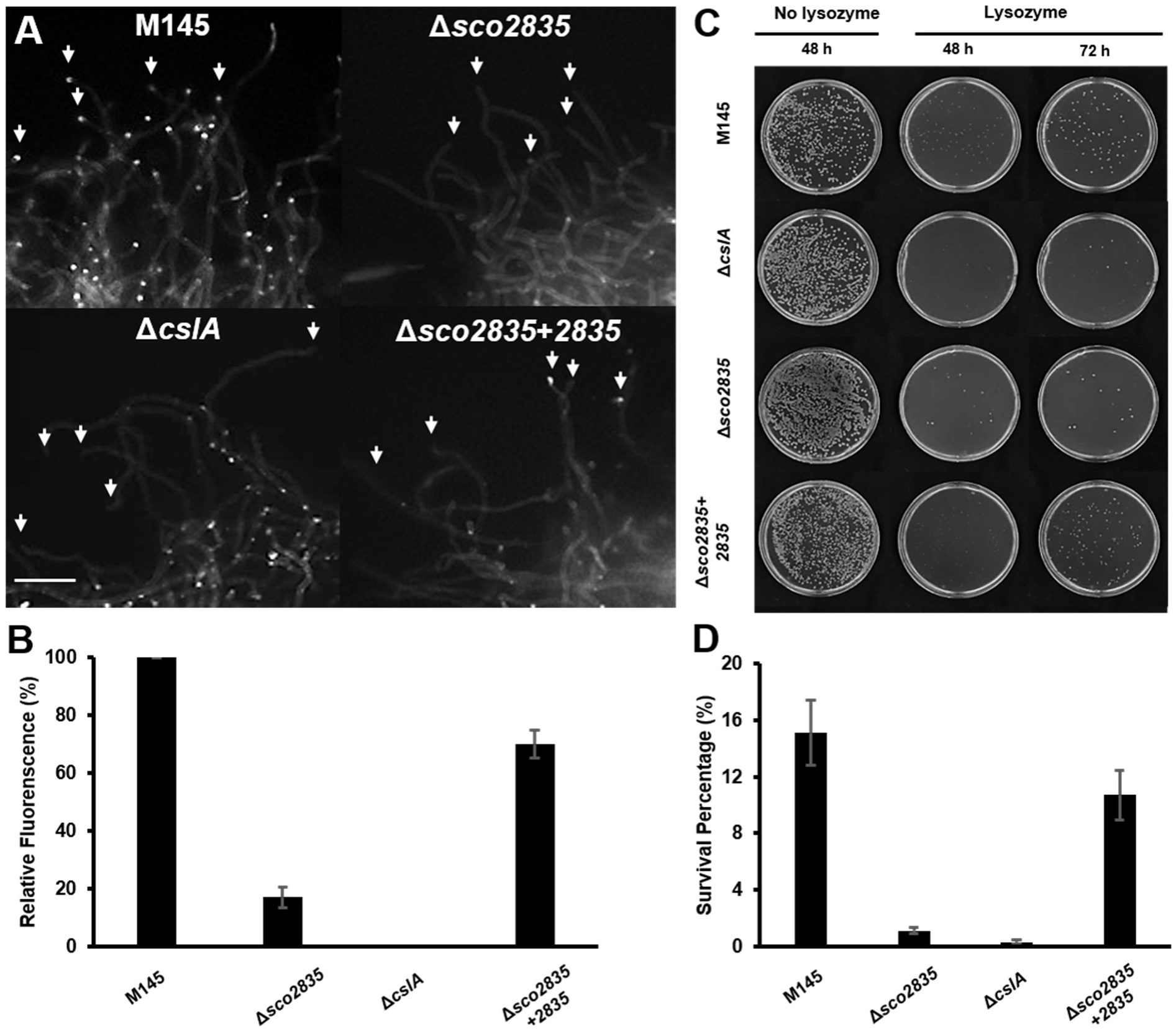
Deletion of *sco2835* impairs the deposition of cellulose-like glycan at hyphal tips. (A) Deposition of the β-(1,4)-glycan at hyphal tips is reduced in the absence of SCO2835. Calcofluor white (CFW) staining was used to detect β-(1,4) glycans in *S. coelicolor* strains lacking genes involved in glycan biosynthesis and degradation. As expected, tip staining (arrowheads) is evident in the parental strain and absent in the Δ*cslA* mutant. Tip staining is reduced in the Δ*sco2835* mutants. The complemented single mutants expressing SCO2835 under the control of the constitutive *gapAp* show an increased staining compared to the mutant. Scale bars represent 20 μm. (B) Quantitative analysis of the amount of β-(1,4)-glycans present at hyphal tips of *Streptomyces* strains. For each strain, 20 tips were measured. The total fluorescence in each strain was corrected for the fluorescence measured in Δ*cslA*, which does not produce the β-(1,4)-glycan. Fluorescence detected for the M145 strain was set to 100%. Error bars represent the standard error of the mean. (C) Growth of M145, Δ*cslA*, Δ*sco2835* and complementation strain on plates with or without lysozyme (0.25 mg mL^-1^). Less growth is observed for Δ*cslA* and Δ*sco2835* on plates containing lysozyme. And the complement strain presents similar growth results as M145. (D) Survival percentage of each strain on medium contains 0.25 mg mL^-1^ lysozyme. Δ*sco2835* presents lower survival percentage than parental strain M145, and complement strain presents a similar survival percentage as M145.

Given the protective role of this glycan, we next assessed the susceptibility of these strains to lysozyme. The Δ*sco2835* was significantly more susceptible to lysozyme than the wild-type M145 strain, while complementation with *sco2835* constitutive expressed under the control of *gapAp* promoter partially restored resistance (Fig. 2C). Quantitative survival analysis showed that 15.1% of wild-type M145 cells remained viable when exposure to 0.25 mg mL⁻¹ lysozyme, compared with only 1.1% of Δ*sco2835* cells. Complementation increased the survival rate of the mutant to 10.7% (Fig. 2D). Together, these results indicate that SCO2835 contributes to lysozyme resistance and supports cell wall integrity at hyphal tips.

### SCO2835 interacts with StlP, CslA and CslZ at the membrane-PG interface of hyphal tips

Having established that SCO2835 localizes at hyphal tips, we next examined whether it is secreted and how it associates with the cellulose-like glycan biosynthetic machinery. To investigate the cellular localization of SCO2835, we first assessed its membrane topology using a β-lactamase secretion assay. For this purpose, the predicted N-terminal signal peptide (corresponding to the first 90 bp of *sco2835*) was fused to the N-terminal of BlaM lacking its native signal peptide. A functional signal peptide would lead to BlaM secretion, thereby conferring resistance to β-lactam antibiotics such as ampicillin. Indeed, cells expressing the SCO2835 signal peptide-BlaM (N_90_-BlaM) fusion were able to grow on LB medium supplemented with 100 μg mL⁻¹ ampicillin (Fig. 3A). These results demonstrate that the N-terminal 30 amino acids of SCO2835 constitute a functional signal peptide and indicate that SCO2835 is secreted.

**Figure 3.**
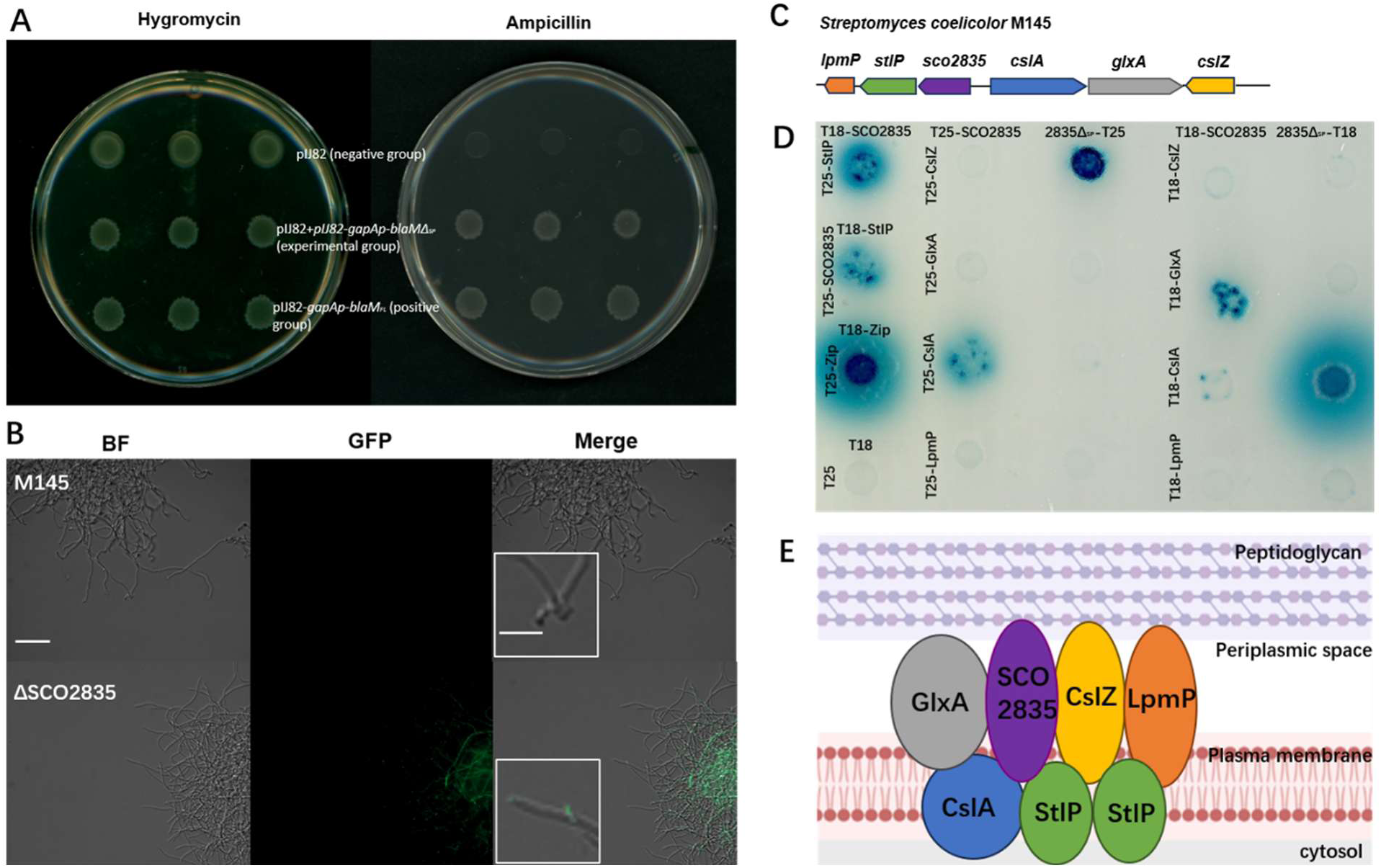
(A) β-Lactamase assay. Plasmid pIJ82 (conferring hygromycin resistance) was used as the expression vector. The empty vector served as the negative control, while *blaM* with its native signal peptide and a *gapAp* promoter served as the positive control. In the experimental construct, the signal peptide of *blaM* was replaced with the N-terminal 90 bp of SCO2835. *E. coli* DH5α harboring the experimental construct was able to grow on medium containing ampicillin, indicating that the N-terminal 90 bp of SCO2835 encodes a functional signal peptide. (B) Localization of SCO2835. Compared with M145, sfGFP signals were detected mainly at tips except diffuse signal of pellets in strains containing SCO2835-sfGFP fusion protein. Scale bar presents 20 μm in main image and 1 μm in inlays, respectively. (C) Cellulose-like glycan biosynthetic gene cluster in *S. coelicolor*. (D) Bacterial two-hybrid assay of putative interactions between SCO2835 and other members in gene cluster. Co-transformants of *E. coli* BTH101 strains were spotted on M63B1 plates with X-Gal as the indicator. Plates were imaged after 5-days growth at 30 ℃. Blue colonies represent (strong) interactions. Co-transformants containing pKT25/pUT18C and pKT25-Zip/pUT18-Zip were used as negative and positive controls, respectively. (D) Model of SCO2835-involved cellulose-like glycan biosynthesis complex.

To determine the subcellular localization of SCO2835, we generated an SCO2835-sfGFP fusion and examined its distribution by fluorescence microscopy (Fig. 3B). Across the mycelium, SCO2835-sfGFP formed distinct fluorescent foci, which were reproducibly observed in a subset of hyphal tips (Fig. 3B), suggesting that SCO2835 is enriched at sites of active growing hyphae.

We then used bacterial two-hybrids assay to test the interaction of SCO2835 with other components of cellulose-like glycan biosynthetic complex (Fig. 3C). Each of full-length proteins (LpmP, SCO2835, CslA, GlxA or CslZ) was fused to the N-terminal of T25 or T18 fragments of adenylate cyclase, whereas SCO2835 corresponding truncated version lacking the signal peptide were fused to the C-terminal of those fragments, respectively. Co-transformation assays revealed a robust interaction between SCO2835 with CslZ, StlP, CslA and GlxA (Fig. 3D). Taken together, these results demonstrate the association of SCO2835 with StlP, CslA, GlxA and CslZ at the membrane-PG interface (Fig. 3E).

### SCO2835 binds to several β-(1,4)-linked glycans

Bioinformatic analysis predicted two conserved domains in SCO2835, including a NlpC/P60 like domain and a PG binding domain (Supplementary Fig. 1), suggesting SCO2835 potentially contributes to cellulose-like glycan secretion through interaction with carbohydrate polymers. To test this directly, we purified a soluble, C-terminally His-tagged variant lacking the N-terminal 70 residues (Fig. 4A) and tested its binding ability to several β-(1,4)-linked glycans, including cellulose, α-chitin and PG. Western blot analysis showed that SCO2835 bound to α-chitin and cellulose, whereas no binding to *B. subtilis* PG was observed (Fig. 4B). Interestingly, incubation with isolated PG sacculi from *S. coelicolor* resulted in rapid disappearance of the SCO2835 protein (Supplementary Fig. 2), suggesting that components associated with the sacculus may affect protein stability. To investigate whether WTA contributed to this effect, we depleted the WTA from PG sacculi with HCl. Indeed, WTA depletion improved SCO2835 recovery and revealed weak binding to *S. coelicolor* PG (Fig. 4C and Supplementary Fig. 2). In addition, we examined SCO2835 binding to PG sacculi isolated from *S. lividans* with or without WTA removal. Similarly, WTA depletion significantly enhanced the association of SCO2835 with PG (Fig. 4D). Together, these results demonstrate that SCO2835 associates with β-(1,4)-linked glycans, suggesting that its glycan-binding activity may contribute to the deposition of cellulose-like glycan at the cell surface of hyphal tips.

**Figure 4.**
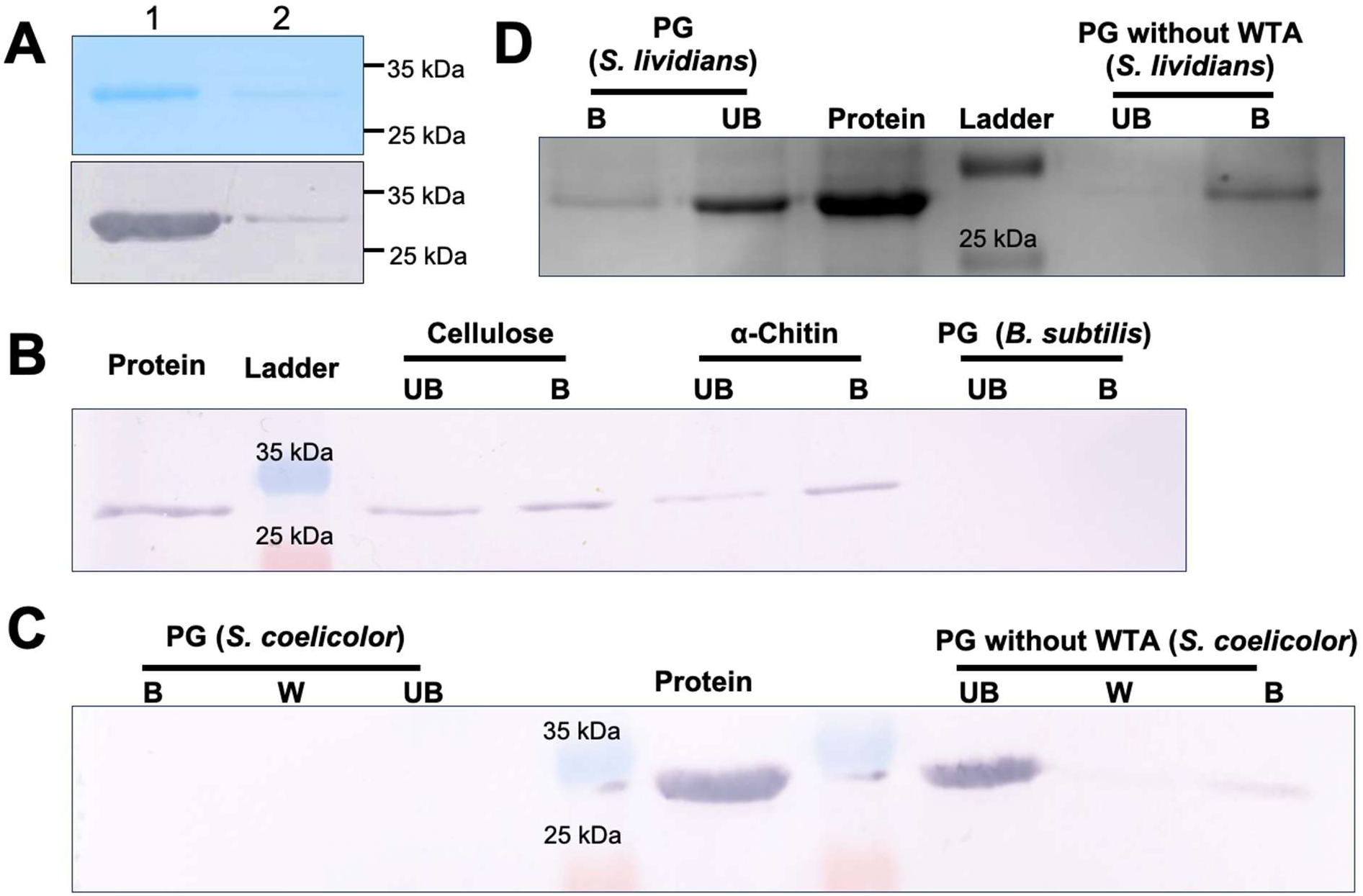
SCO2835 purification and substrate binding assays. (A) Purified SCO2835 (31.2 kDa) analyzed by 12.5% SDS-PAGE (top panel) and Western blotting (bottom panel). Lane 1 contains 10-fold concentrated purified protein, and lane 2 contains 10 μL of the 500 mM imidazole elution fraction. (B) Substrate binding assay using cellulose, α-chitin, and PG from *B. subtilis*. (C) Substrate binding assay using PG from *S. coelicolor*, either untreated or HCl-treated to remove wall teichoic acids (WTAs). (D) Substrate binding assay using PG from *S. lividans*, either untreated or HCl-treated to remove WTAs. For panels B-D, purified SCO2835 (10 μg) was incubated with the indicated substrates at room temperature for 2 h. Following centrifugation, the supernatant was collected as the unbound protein fraction (UB), while the pellet was washed three times with HEPES buffer 2 (W) and subsequently processed to recover the bound protein fraction (B). Protein fractions were analysed either by Western blotting using an anti-His antibody (B and C) or by 12.5% SDS-PAGE (D). Original uncropped gels and blots are provided in Additional file 2.

## DISCUSSION

Polysaccharides secretion has been extensively studied in Gram-negative bacteria, where the Bcs cellulose secretion system coordinates glycan synthesis and translocation across the cell envelop [31] [32, 33]. In Gram-positive bacteria, the thick PG layer presents a distinct barrier to the deposition of extracellular polysaccharides. In *S. coelicolor*, the proper deposition of a cellulose-like glycan at cell surface requires the glycan synthase CslA-GlxA complex [16], the PG-remodeling proteins LpmP and CslZ [17], and the scaffold protein StlP [18]. Here, we identified SCO2835 as an additional component associated with this machinery.

The interactions of SCO2835 with both the glycan synthase components CslA and GlxA, as well as the PG-remodeling protein CslZ suggest that it may contribute to the spatial organization or functional coordination of glycan synthesis and cell-wall remodeling. This possibility is further supported by the phenotypic similarity between the *sco2835* and *stlP* mutants, given the proposed role of StlP in organizing the cellulose-like glycan deposition machinery within a membrane microdomain at hyphal tips [18]. In addition, we also noticed that SCO2835 interacts with cellulose in vitro, raising the possibility that it interacts and stabilizes the nascent glycan chain during the translocation across the periplasm space of *Streptomyces*. However, the biochemical binding assays do not establish direct interaction with nascent cellulose-like glycan chain in vivo, and the molecular basis of glycan recognition remains unclear.

Our PG-binding assays revealed that WTA influences the recovery and apparent PG association of SCO2835. Incubation with untreated *S. coelicolor* PG sacculi resulted in rapid protein degradation, whereas WTA depletion by acid treatment improved protein recovery and revealed weak PG association. WTA depletion also increased the apparent association of SCO2835 with *S. lividans* PG. These observations suggest that WTA or other components associated with the native cell-wall preparation influence SCO2835 stability or accessibility to PG. However, the degradation observed with untreated *S. coelicolor* PG prevents a definitive assessment of WTA-dependent binding, and the current data does not establish whether WTA directly inhibits SCO2835-PG interactions or indirectly affects protein stability or PG accessibility. Given the importance of WTA in maintaining cell-envelope architecture in *S. coelicolor* [34], it is plausible that WTA contributes to the regulation of SCO2835 association with the cell wall. Further experiments will be required to determine whether this effect influences the spatial organization of glycan deposition in vivo.

Several questions remain regarding the molecular function of SCO2835 and its relationship with StlP-associated machinery. Despite using complemented approaches, we were unable to demonstrate direct PG cleavage or endopeptidase activity for SCO2835 Its interactions with CslA, GlxA, and CslZ may reflect a role in organizing the secretion machinery, but the functional consequences of these interactions remain unknown. Future studies should clarify whether SCO2835 possesses catalytic activity, how its interactions with PG and β-(1,4)-linked glycans are regulated, and whether its localization or function depends on StlP and WTA. Collectively, our findings identify SCO2835 as a potential link between glycan synthesis, PG interactions, and cell-surface organization, providing new insight into how spatially coordinated cell-wall processes may facilitate extracellular polysaccharide deposition in *Streptomyces*.

## CONCLUSIONS

Cellulose-like glycan secretion in bacteria requires the coordinated activity of biosynthetic and export components to ensure its proper deposition at the cell surface. In *Streptomyces coelicolor*, this process is spatially restricted to growing hyphal tips, where the glycan contributes to cell-envelope integrity and protection against environmental stresses. However, how the secretion machinery is organized and how the newly synthesized glycan is deposited across the cell envelope remain poorly understood. In this study, we identify SCO2835 as an important component of this process. SCO2835 is secreted and preferentially localizes to actively growing hyphal tips, where it interacts with several components of the cellulose-like glycan biosynthetic machinery, including StlP, CslA, GlxA and CslZ. Loss of SCO2835 impairs glycan deposition at hyphal tips, increases susceptibility to lysozyme and hyperosmotic stress, and promotes the formation of cell wall-deficient cells. Furthermore, SCO2835 binds several β-(1,4)-linked glycans, including cellulose and peptidoglycan, although its association with peptidoglycan is influenced by wall teichoic acids. Together, our findings suggest that SCO2835 contributes to the spatial organization of the cellulose-like glycan secretion machinery and facilitates glycan deposition at the cell surface, thereby linking polysaccharide secretion to cell-envelope integrity and hyphal morphogenesis.

## DECLARATIONS

### Ethics approval and consent to participate

Not applicable.

### Consent for publication

Not applicable.

### Availability of data and materials

All data is available if required.

### Competing interests

The authors declare that they have no competing interests.

### Funding

Not applicable.

### Authors’ contributions

Conceptualization, CY, XZ, CD; Image analysis, CY, JW; writing-original draft, CY; writing-review and editing, XZ, CD;

## Acknowledgements

Not applicable.

## Supplement information

**Supplementary Figure 1.**
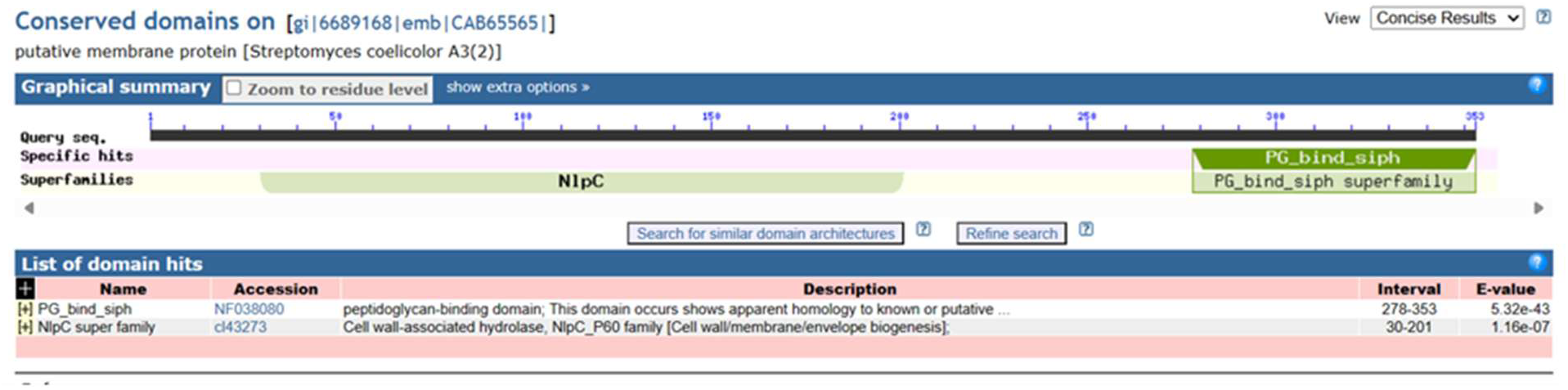
Conserved domains prediction of SCO2835. SCO2835 consists of an NlpC/P60 family domain and a PG binding domain.

**Supplementary Figure 2.**
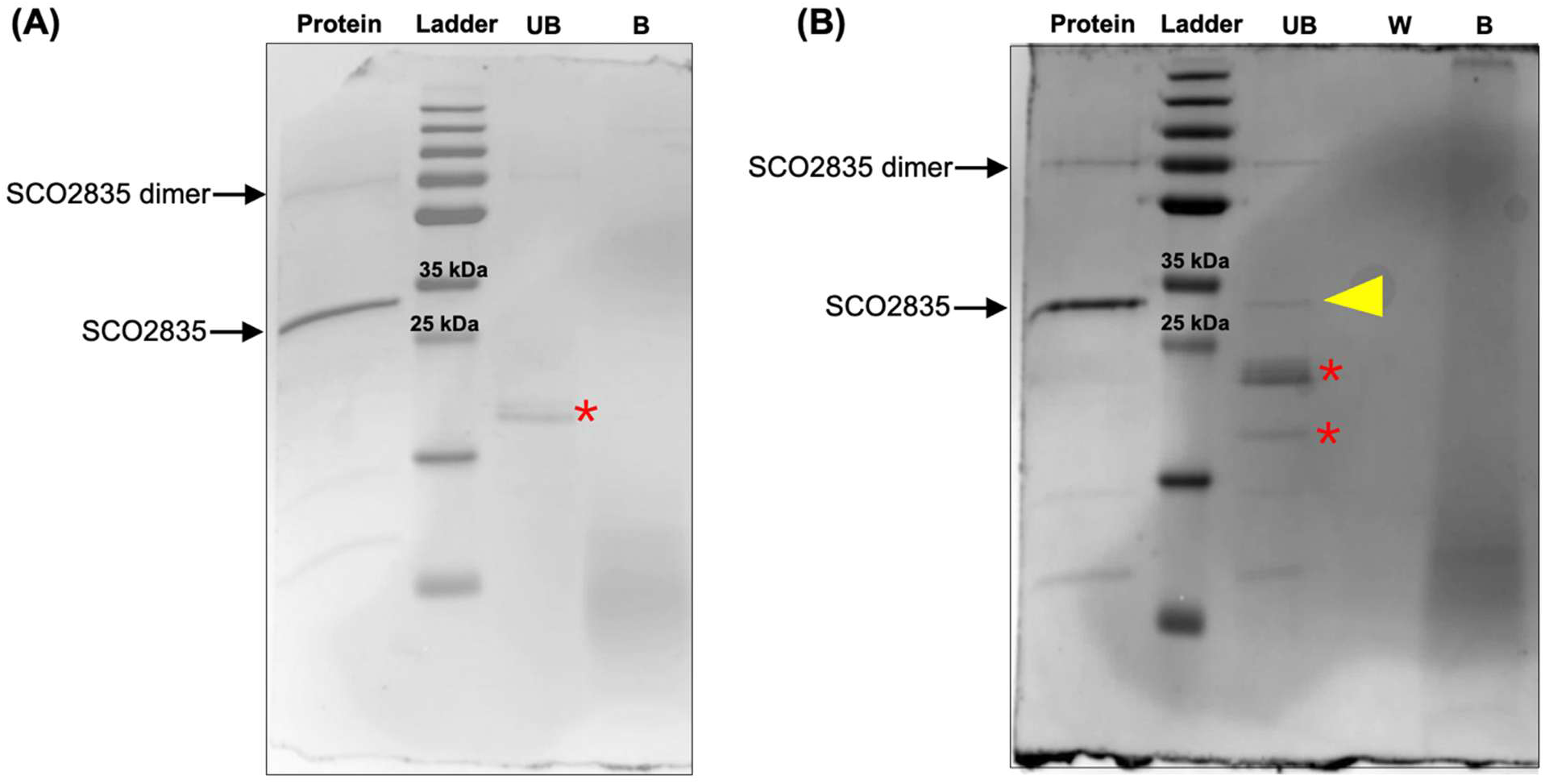
Removal of wall teichoic acids (WTAs) from *S. coelicolor* PG enhances the stability of SCO2835. Purified SCO2835 (10 μg) was incubated with PG from *S. coelicolor*, either untreated (A) or HCl-treated to remove WTAs (B), at room temperature for 2 h. Following centrifugation, the supernatant was collected as the unbound protein fraction (UB), while the pellet was washed three times with HEPES buffer 2 (W), resuspended, and boiled for 10 min in loading buffer containing DTT to recover the bound protein fraction (B). Samples were subsequently analysed by SDS-PAGE using a 12.5% gel. The assay was performed with at least two independent replicates. The yellow arrow indicates the intact SCO2835 protein retained in the WTA-depleted PG fraction (B), whereas the asterisk indicates SCO2835 degradation products when incubated with PG. Original uncropped gels are provided in Additional file 2.

**Supplementary Table 1.** Strains used in this study.

| **Strain** | **Description** | **Reference** |
|---|---|---|
| *Streptomyces* |  |  |
| *S. coelicolor* M145 | Wild-type *Streptomyces coelicolor* strain | Laboratory collection |
| *S. lividans 66* | Wild-type *Streptomyces lividians* strain | Laboratory collection |
| Δ*sco2835* | M145 lacking the *sco2835* gene | This work |
| Δ*cslA* | M145 lacking the *cslA* gene | [17] |
| Δ*stlP* | M145 lacking the *stlP* gene | [18] |
| Δ*sco2835*+*2835* | *S. coelicolor* Δ*sco2835* containing pIJ82-*gapAp-2835* that constitutively expresses SCO2835 from the *gapAp* promoter | This work |
| Δ*sco2835*+*sco2835-sfGFP* | *S. coelicolor* Δ*sco2835* containing pIJ82-*gapAp*sco*2835sfGFP* that constitutively expresses SCO2835-sfGFP fusion protein from the *gapAp* promoter | This work |
| *E. coli* |  |  |
| DH5α | F- Φ80lacZDM15, Δ(lacZYA-argF), for cloning | Laboratory collection |
| BL21(DE3) | *Lon*, *ompT*, *gal*, λDE3, for protein expression | Laboratory collection |
| ET12567(pUZ8002) | *dam- dcm- hsdS*, RP4 transfer gene | Laboratory collection |
| DH5α+pIJ82 | DH5α containing pIJ82 | This study |
| DH5α+ pIJ82-*gapAp-blaM<sub>ΔSP</sub>* | DH5α containing pIJ82- *gapAp-blaM<sub>ΔSP</sub>* | This study |
| DH5α+ pIJ82-*gapAp-blaM<sub>FL</sub>* | DH5α containing pIJ82-gapAp-*blaM<sub>FL</sub>* | This study |
| BTH101 | *F-, cya-99, araD139, galE15, galK16, rpsL1 (Str<sup>r</sup>), hsdR2, mcrA1, mcrB1* | Laboratory collection |
| BTH1 | BTH101 strain containing pXZ22 and pXZ19 that expresses fusion protein T25-2835 and T18-LpmP | This study |
| BTH2 | BTH101 strain containing pXZ22 and pXZ25 that expresses fusion protein T25-2835 and T18-CslA | This study |
| BTH3 | BTH101 strain containing pXZ22 and pXZ27 that expresses fusion protein T25-2835 and T18-GlxA | This study |
| BTH4 | BTH101 strain containing pXZ22 and pXZ9 that expresses fusion protein T25-2835 and T18-CslZ | This study |
| BTH5 | BTH101 strain containing 2835<sub>ΔSP</sub>-T25 and pXZ19 that expresses fusion protein 2835<sub>ΔSP</sub>-T25 and T18-LpmP | This study |
| BTH6 | BTH101 strain containing 2835<sub>ΔSP</sub>-T25 and pXZ25 that expresses fusion protein 2835<sub>ΔSP</sub>-T25 and T18-CslA | This study |
| BTH7 | BTH101 strain containing 2835<sub>ΔSP</sub>-T25 and pXZ27 that expresses fusion protein 2835ΔSP-T25 and T18-GlxA | This study |
| BTH8 | BTH101 strain containing 2835<sub>ΔSP</sub>-T25 and pXZ9 that expresses fusion protein 2835<sub>ΔSP</sub>-T25 and T18-CslZ | This study |
| BTH9 | BTH101 strain containing pXZ23 and pXZ6 that expresses fusion protein T18-2835 and T25-LpmP | This study |
| BTH10 | BTH101 strain containing pXZ23 and pXZ24 that expresses fusion protein T18-2835 and T25-GlxA | This study |
| BTH11 | BTH101 strain containing pXZ23 and pXZ26 that expresses fusion protein T18-2835 and T25-GlxA | This study |
| BTH12 | BTH101 strain containing pXZ23 and pXZ28 that expresses fusion protein T18-2835 and T25-CslZ | This study |
| BTH13 | BTH101 strain containing 2835<sub>ΔSP</sub>-T18 and pXZ6 that expresses fusion protein 2835<sub>ΔSP</sub>-T18 and T25-LpmP | This study |
| BTH14 | BTH101 strain containing 2835<sub>ΔSP</sub>-T18 and pXZ24 that expresses fusion protein 2835<sub>ΔSP</sub>-T18 and T25-CslA | This study |
| BTH15 | BTH101 strain containing 2835<sub>ΔSP</sub>-T18 and pXZ26 that expresses fusion protein 2835<sub>ΔSP</sub>-T18 and T25-GlxA | This study |
| BTH16 | BTH101 strain containing 2835<sub>ΔSP</sub>-T18 and pXZ28 that expresses fusion protein 2835<sub>ΔSP</sub>-T18 and T25-CslZ | This study |
| BTH17 | BTH101 strain containing pKT25 and pUT18C | Laboratory collection |
| BTH18 | BTH101 strain containing pKT25-Zip and pUT18C-Zip | Laboratory collection |
| BTH101+ pXZ21/pXZ22 | BTH101 strain containing pXZ22 and pXZ21 that expresses fusion protein T25-2835 and T18-StlP | [18] |
| BTH101+ pXZ20/pXZ23 | BTH101 strain containing pXZ23 and pXZ20 that expresses fusion protein T18-2835 and T25-StlP | [18] |

**Supplementary Table 2.**
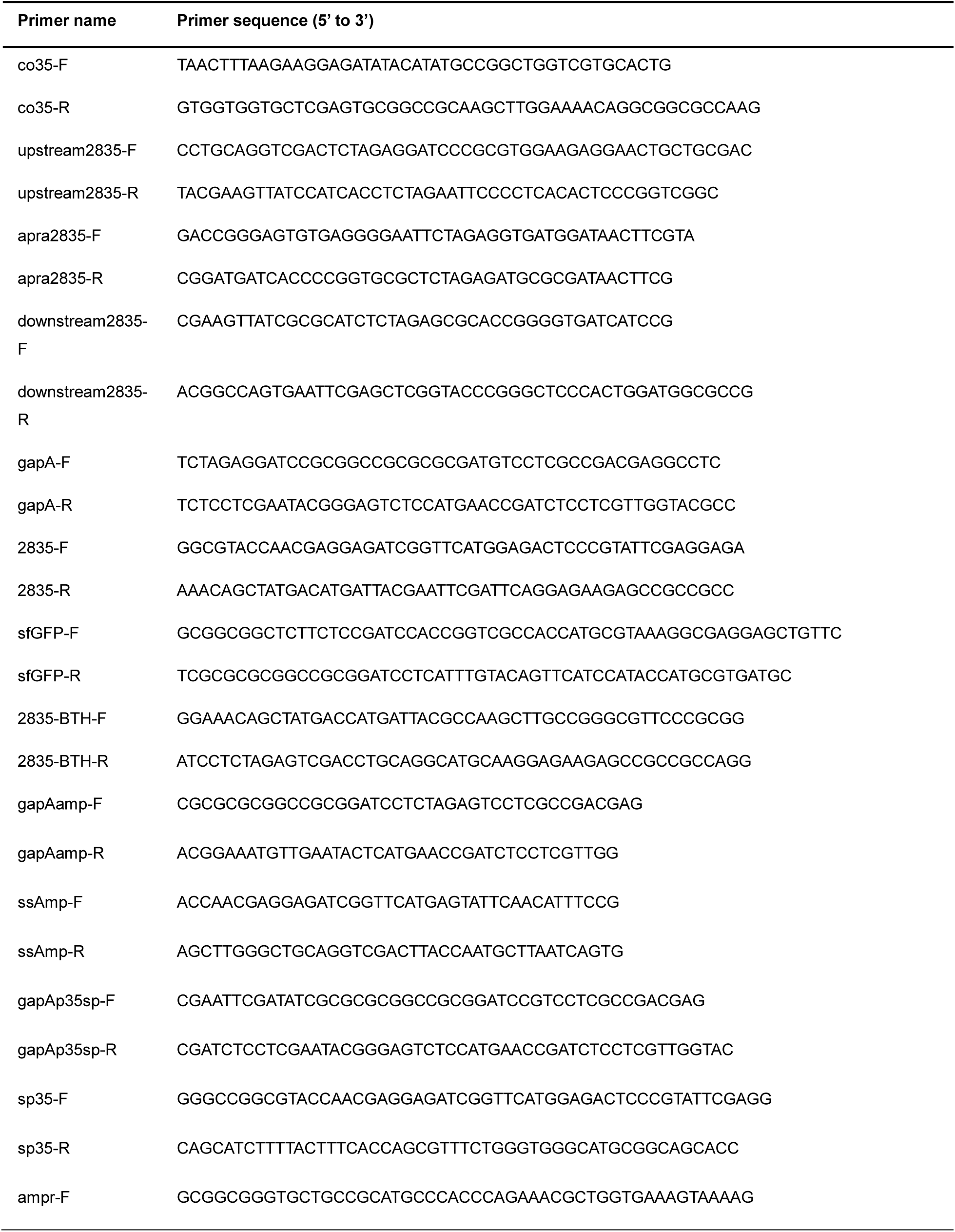
List of primers used in this study.

**Supplementary Table 3.** Plasmids used in this study.

| **Plasmid** | **Description** | **Reference** |
|---|---|---|
| pET21b-sco2835 | pET21b containing nucleotides 211–1059 of the *S. coelicolor* 2835 gene | This study |
| pWHM3-KO2835 | pWHM3 derivative containing the flanking regions of the *S. coelicolor sco2835* gene interspersed by the apramycin-loxP cassette | This study |
| pUWL-Cre | Plasmid carrying a Cre-lox recombinase sequence to remove apramycin cassette | [25] |
| pIJ82-*gapAp2835* | pIJ82 containing *sco2835* expressed from the constitutive *gapAp* promoter | This study |
| pIJ82 | pIJ82 plasmid | Laboratory collection |
| pIJ82-*gapAp*-*blaM<sub>FL</sub>* | pIJ82 containing *blaM* expressed from the constitutive *gapAp* promoter | This study |
| pIJ82-*gapAp*-*blaMΔ<sub>SP</sub>* | pIJ82 containing *blaM* and signal peptide replaced by N terminal 90 bp of *sco2835* | This study |
| pIJ82-s*co2835sfGFP* | pIJ82 plasmid containing SCO2835-sfGFP fusion protein expressed from the constitutive *gapAp* promoter | This study |
| 2835Δ<sub>SP</sub>-T25 | pKNT25 containing nucleotides 211–1059 of *sco2835* | This study |
| 2835Δ<sub>SP</sub>-T18 | pUT18 containing nucleotides 211–1059 of *sco2835* | This study |
| pKT25 | pSU40 derivative expressing the T25 fragment of CyaA (amino acids 1–224) | [27] |
| pUT18C | pUC19 derivative expressing the T18 fragment of CyaA (amino acids 225–339) | [27] |
| pKT25-zip | pKT25 plasmid containing a 35-amino-acids-long leucine zipper region of yeast protein GCN4 | [27] |
| pUT18Czip | pUT18C plasmid containing a 35-amino-acids-long leucine zipper region of yeast protein GCN4 | [27] |
| pXZ6 | pKT25 containing nucleotides 1–606 of *lpmP* | [18] |
| pXZ19 | pUT18C containing nucleotides 1–606 of *lpmP* | [18] |
| pXZ20 | pKT25 containing nucleotides 1–1152 of *stlP* | [18] |
| pXZ21 | pUT18C containing nucleotides 1–1152 of *stlP* | [18] |
| pXZ22 | pKT25 containing nucleotides 1–1062 of *sco2835* | [18] |
| pXZ23 | pUT18C containing nucleotides 1–1062 of *sco2835* | [18] |
| pXZ24 | pKT25 containing nucleotides 1–1962 of *cslA* | [18] |
| pXZ25 | pUT18C containing nucleotides 1–1962 of *cslA* | [18] |
| pXZ26 | pKT25 containing nucleotides 1–1938 of *glxA* | [18] |
| pXZ27 | pUT18C containing nucleotides 1–1938 of *glxA* | [18] |
| pXZ28 | pKT25 containing nucleotides 1–999 of *cslZ* | [18] |
| pXZ9 | pUT18C containing nucleotides 1–999 of *cslZ* | [18] |

## Additional files

### Additional file 1

Title: Codon-optimized sequence of SCO2835.

Description: Nucleotide sequence of the codon-optimized SCO2835 gene used for heterologous expression.

### Additional file 2

Title: Original uncropped gels and blots.

Description: Full-length, unprocessed images of the SDS-PAGE gels and anti-His Western blots shown in Fig. 4A-D and Supplementary Fig. 2. Dashed lines indicate gel/membrane edges; boxed regions indicate the areas shown in the corresponding figure panels; molecular weight markers (kDa) are labelled.

